# Hippocampal Change Is Detectable Before Age 60 Even When Level Differences Do Not Yet Reflect Them

**DOI:** 10.64898/2026.12.17.774970

**Authors:** Randy L. Buckner, Gabrielle de Weck

**Affiliations:** Harvard University, Cambridge, MA, USA

## Abstract

Before age 60 differences in hippocampal volume between adults mostly reflect stable levels set early in adulthood. This between-person finding does not, however, imply that midlife change is too small, or too imprecisely measured, to detect in relation to a modifying factor or an intervention. Between-person variance and within-person measurement precision are different. A mean loss of 84 mm^3^ over three years for 55-year-olds, the rate recently estimated by Grødem et al., is about one-eighth of the between-person standard deviation of volume but, critically, of the same order as the error of the within-person change score estimated directly (123 mm^3^ for a standard structural scan and 72 mm^3^ for pooled rapid scans). The standardized within-person change (effect size, *d*_*z*_) is 0.64 with a standard scan and 0.99 or more with pooled rapid scans. Based on these estimates, only about 10 to 20 people would be needed to detect longitudinal change over three years in 55-year-olds; a two-arm intervention trial powered to detect a 50% slowing of atrophy in the same people would need about 50 participants per arm using pooled scans. Similarly, identifying people who carry factors that slow brain aging should be detectable if the slowing is 50% or greater in a small sample or 30% or lower in a practical multi-site study. Hippocampal change before age 60 is detectable and a viable target for exploring modifiers of brain aging.

## INTRODUCTION

In a well-conducted data analysis of brain aging, Grødem et al. (2026) fit a stochastic dynamical model to MRI sessions from thousands of cognitively healthy adults aged 18–97 years. For hippocampal volume, the level present by age 30 explained 87% of the variance between people at age 60. That percentage declined to 45% at age 80 as accumulating atrophy created large differences between people. They further reported that imaging studies have low reliability for detecting between-person differences before the age of 60 that are not simply echoes of baseline variability. Put simply, in middle age, differences between people predominantly reflect where they started and not recently accumulated atrophy.

These findings could be interpreted to imply that hippocampal change before age 60 is too small to be productively explored to understand what modifies brain aging or used as an endpoint in an intervention trial. That interpretation conflates two questions. Grødem et al.’s analyses focus on differences between people, asking how much of the spread of volume at a given age reflects accumulated change to that point. A clinical trial asks a different question: does an intervention shift the average rate of change within people going forward? Similarly, explorations of factors that modify brain aging can target differences between groups of people chosen because they explicitly differ on the factor (e.g., men versus women, people high on a blood or lifestyle factor). For this reason, interventional trials and observational explorations can utilize measurement of within-person longitudinal change that largely cancels the volume differences already present between people.

Here we use Grødem et al.’s published rates of change and reanalysis of longitudinal data from the UK Biobank (Sudlow et al., 2015; Miller et al., 2016) to show that hippocampal atrophy is present and accelerating across the 50s. Combining these rates with estimates of the measurement error of change scores (Elliott et al., 2026), we show that differences in brain aging trajectories should be detectable in studies of people aged 55 with practical sample sizes. We further show how the efficiency of such studies can be improved by employing cluster scanning approaches (Mair et al., 2012; Nielsen et al., 2019; Elliott et al., 2023, 2024; Hanford et al., 2026). Finally, we demonstrate how modifiers of midlife change might be detected through targeted comparisons, even when tests of between-person heterogeneity fail.

## METHODS

### 2.1. Grødem et al. hippocampal volume change rates

Estimates of volume change in the hippocampus from Grødem et al. (2026) were generously supplied by the authors on request. Specifically, total hippocampal volume estimates for each year of age from 18 to 100 were provided of the posterior mean and standard deviation (SD) of the population mean volume *V* and mean change rate d*V*/d*t*, and for the between-person SDs of latent volume and latent change rate. The between-person variance of latent change between each pair of ages was also provided (Section 2.4). The error bars on the Grødem points in Figures 1 and 2A mark ±1 SEM, taken as the posterior SD of the mean change rate (integrated over the three years for Figure 2A). The annual rate at age *a* is the mean change rate divided by the mean volume at the same age, 100 × (−d*V*/d*t*)/*V*. The mean three-year change from baseline age *a*, 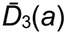, integrates the mean rate from *a* to *a* + 3 (in mm^3^); the three-year loss in percent divides 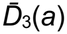 by *V*(*a*).

**Figure 1.**
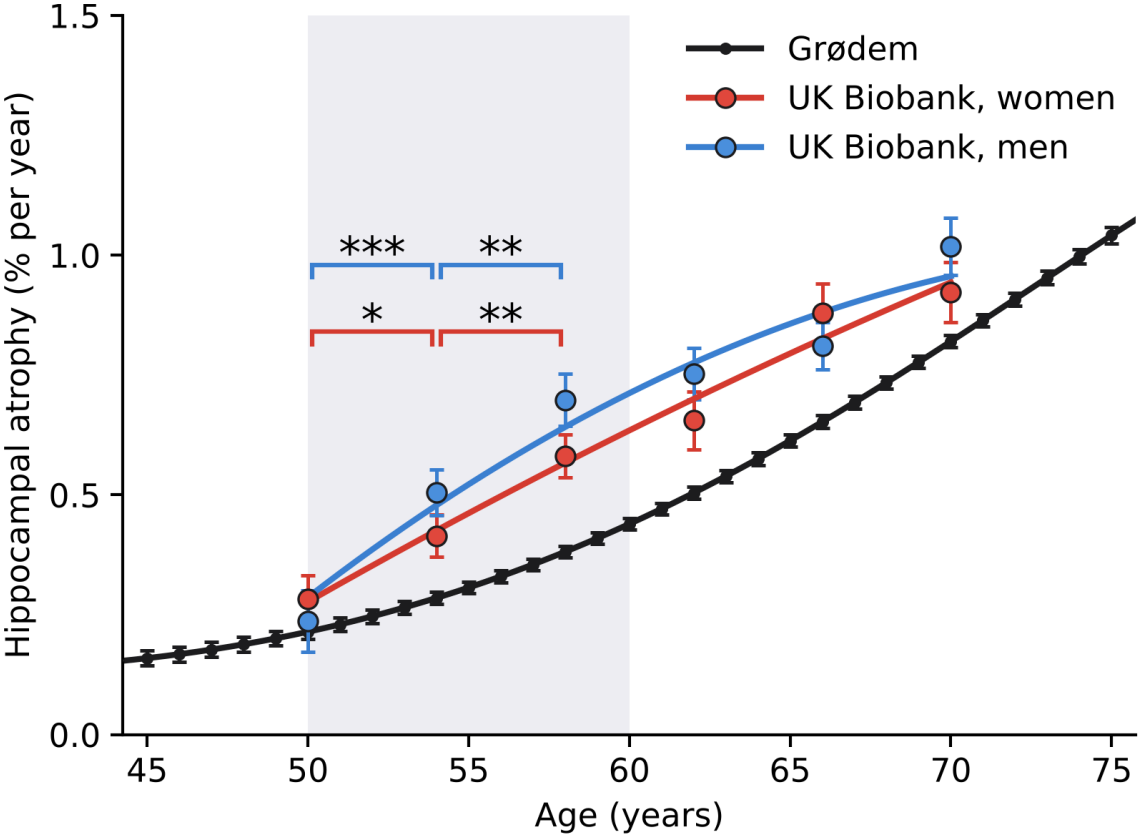
Accelerating hippocampal atrophy is present and reliably detected in people in their 50s. Annual hippocampal atrophy from age 45 to 75 is shown as % per year. Black line: Grødem et al.’s (2026) mean change rate divided by their mean volume at each age (points at each year, ±1 SEM). Red and blue points: UK Biobank longitudinal means estimated for a sample of women (n = 2,054) and an independent sample of men (n = 1,736) in 4-year bins (48–51 to 68–71), plotted at bin centers with ±1 SEM. The lines are fitted quadratic curves. Horizontal bars compare adjacent bins (50 versus 54 and 54 versus 58) separately for women (red) and men (blue) using unpaired Welch *t*-tests (\**p* < 0.05, \*\**p* < 0.01, \*\*\**p* < 0.001). The shaded column marks ages 50–60. Both sources show clear atrophy throughout the band, accelerating from ages 50 to 60.

**Figure 2.**
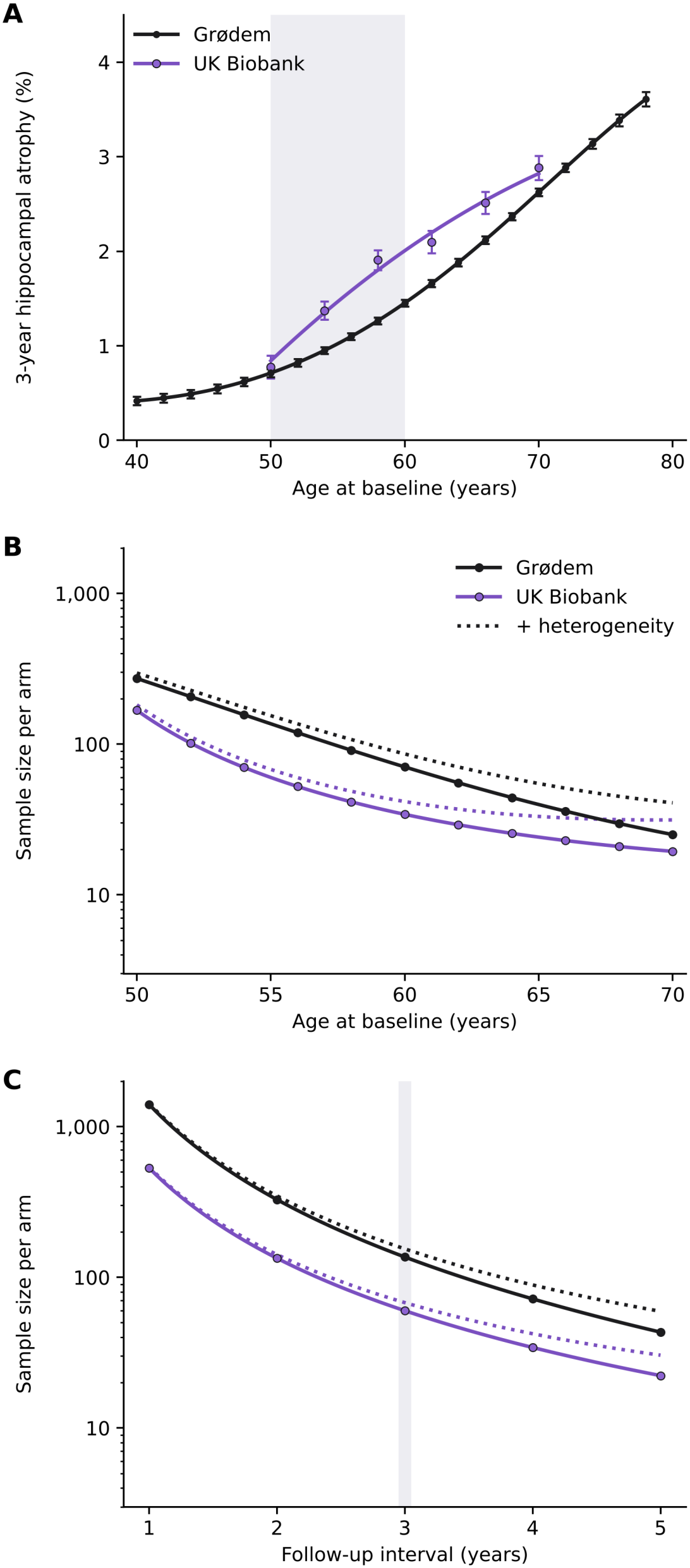
Expected hippocampal atrophy in midlife and the sample sizes required to detect differences. (**A**) Longitudinal volume loss (atrophy) over three years in percent using Grødem et al.’s rate (black line; points, ±1 SEM) and the UK Biobank rate estimated for women and men combined (purple line; points, 4-year bins ±1 SEM; line, fitted curves). The shaded column shows ages 50–60. Note that estimated longitudinal change in hippocampal volume is roughly between 1% and 1.5% at age 55. (**B**) Required sample size per arm to detect a 50% slowing of atrophy in a two-arm trial with scans at baseline and follow-up at three years (80% power, two-sided α = 0.05). Black line: Grødem et al.’s estimates; purple line: the UK Biobank estimates. The lines show the sample size needed with a standard scan (*σ*^2^_ε_ = 15,240 mm^6^). Solid lines count measurement error only; dotted lines add Grødem et al.’s between-person variation in change for each baseline age (45 mm^3^ at age 55). (**C**) Required sample size per arm at age 55 by follow-up interval illustrates that power to detect a difference is strongly affected by the length of the follow-up interval. Colors and line styles are the same as in B, with dotted lines using Grødem et al.’s between-person variation for each interval (15 to 76 mm^3^ over one to five years), and the shaded column marks three years, where the values equal those in B at age 55.

### 2.2. UK Biobank hippocampal volume change rates

To obtain direct estimates of the rate of volume change in the hippocampus, longitudinal data from the UK Biobank (Sudlow et al., 2015; Miller et al., 2016) were reanalyzed using the procedures and sample reported in Elliott et al. (2026) via application 67237. Mean annualized change in hippocampal volume taken from the longitudinal data, in mm^3^ per year, was estimated separately for women and men in 4-year bins of age at first scan from 48–51 to 68–71 (2,054 women and 1,736 men). From the youngest to oldest bins, n = 213, 410, 382, 407, 339, 303 for women, and n = 147, 300, 319, 306, 348, 316 for men. Curves used a quadratic fit to the bin means with weights 1/SEM^2^. The three-year loss beginning at each age *a* applies the fitted annual rate *r*(*a*) for three years, 100 × [1 − (1 − *r*(*a*)/100)^3^]. For sample size calculations, the fitted rates in mm^3^ were averaged across women and men and multiplied by the follow-up interval. Figure 2A shows the same average in percent. Adjacent bins were compared within women and within men separately with unpaired Welch *t*-tests on annualized % change, computed from the bin means, SDs and sample sizes. Analysis using age as a continuous variable yielded convergent results.

### 2.3. Measurement error of hippocampal volume

Measurement error variance of hippocampal volume was estimated directly from the data reported in Elliott et al. (2026), which contains sessions repeated across test-retest days within each person that included standard Alzheimer’s Disease Neuroimaging Initiative (ADNI) structural T1w scans (each scan 5 min 12 s; Gunter et al., 2017) and 8 pooled rapid compressed-sensing (CS) T1w scans (each scan 1 min 12 s; Elliott et al., 2023, 2024). Each person acquired relevant data across six MRI days, with test-retest pairs of sessions on separate days (a mean of 7.7 days apart) at baseline and at about 6 and 12 months later, allowing each person’s change over the year to be estimated twice for each scan type. The sample (N=38) was heterogeneous with 32 of the 38 participants ages 55-89 and 14 with clinical impairment.

To estimate the measurement error of the change score, the first-day (test) and second-day (retest) sessions were processed in separate within-subject templates of the FreeSurfer longitudinal stream (Reuter et al., 2012), providing two separate estimates of the change between the first and last sessions, *D*_i1_ and *D*_i2_, per person and scan type. The part of the error variance of one change score that differs between days is Σ(*D*_i1_ − *D*_i2_)^2^/2*n*, which is 13,870 mm^6^ (SD 118 mm^3^) for the standard ADNI scan and 3,850 mm^6^ (SD 62 mm^3^) for the average of 8 rapid CS scans. Note the unit is mm^6^ because the voxels are in mm^3^ and the variance is the SD squared.

For Figures 3–5 and the 16 rapid columns of Tables 2 and 3, the change scores from the two days of each timepoint were averaged. Because the two days use data processed using separate templates, the average has about half the error variance of one day for error that differs between days, yielding 1,920 mm^6^ (SD 44 mm^3^) for 16 rapid scans over two days. Errors may nonetheless not be independent between sessions that are close in time. Measures derived from MRI can drift with the absolute date of acquisition (Alfaro-Almagro et al., 2021), so the two days of a timepoint, here about a week apart, might share error that differs between timepoints months apart. Such error is not reduced by averaging, and because it cancels between test and retest, it is also absent from the estimates above as derived from the procedures of Elliott et al. (2026).

**Table 1.**
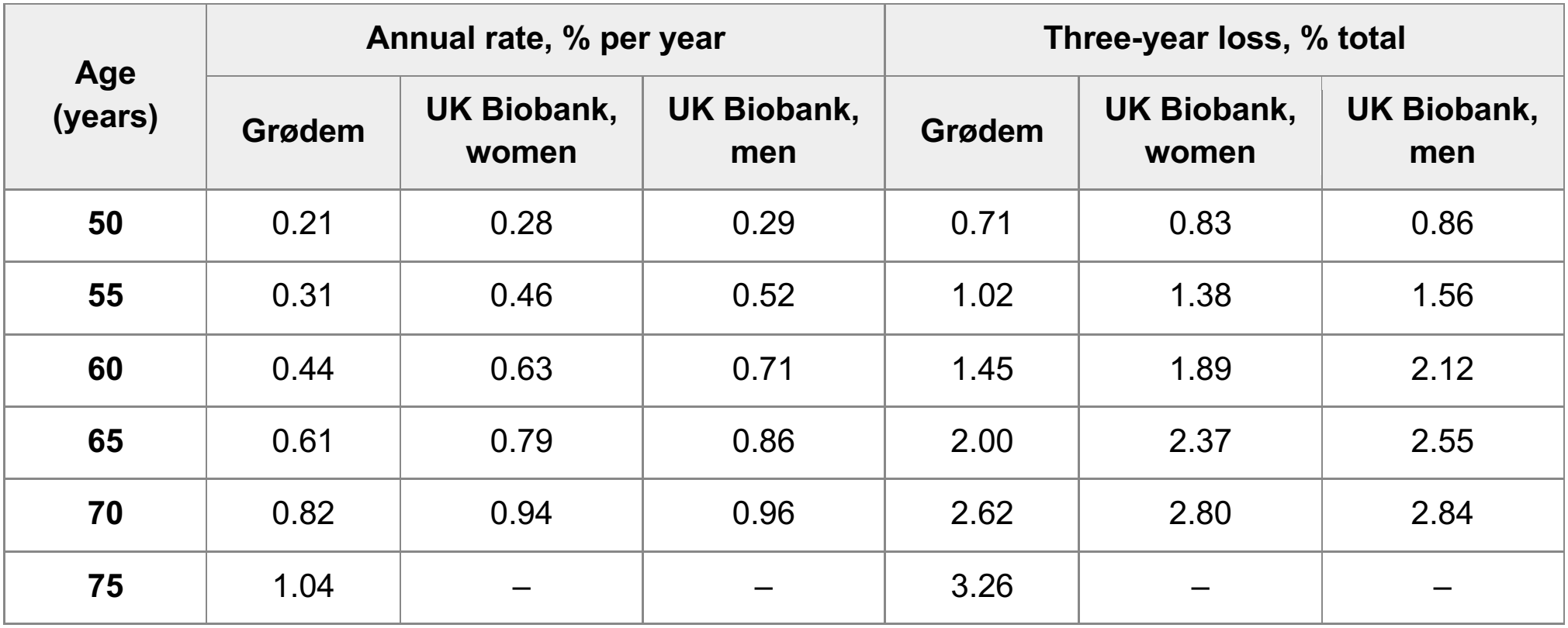
Hippocampal atrophy by age is shown for the multiple estimates. Annual rate in % per year (Figure 1) and loss over the next three years in % (Figure 2A). Atrophy is shown as a positive number. Grødem values come from Grødem et al. (2026) provided by the authors on request. UK Biobank values come from the curves fitted to the 4-year bins in Figure 1 (see Section 2.2). The three-year loss applies the annual rate at each age for three years. Dashes mark ages outside the bins analyzed owing to too few samples.

**Table 2.**
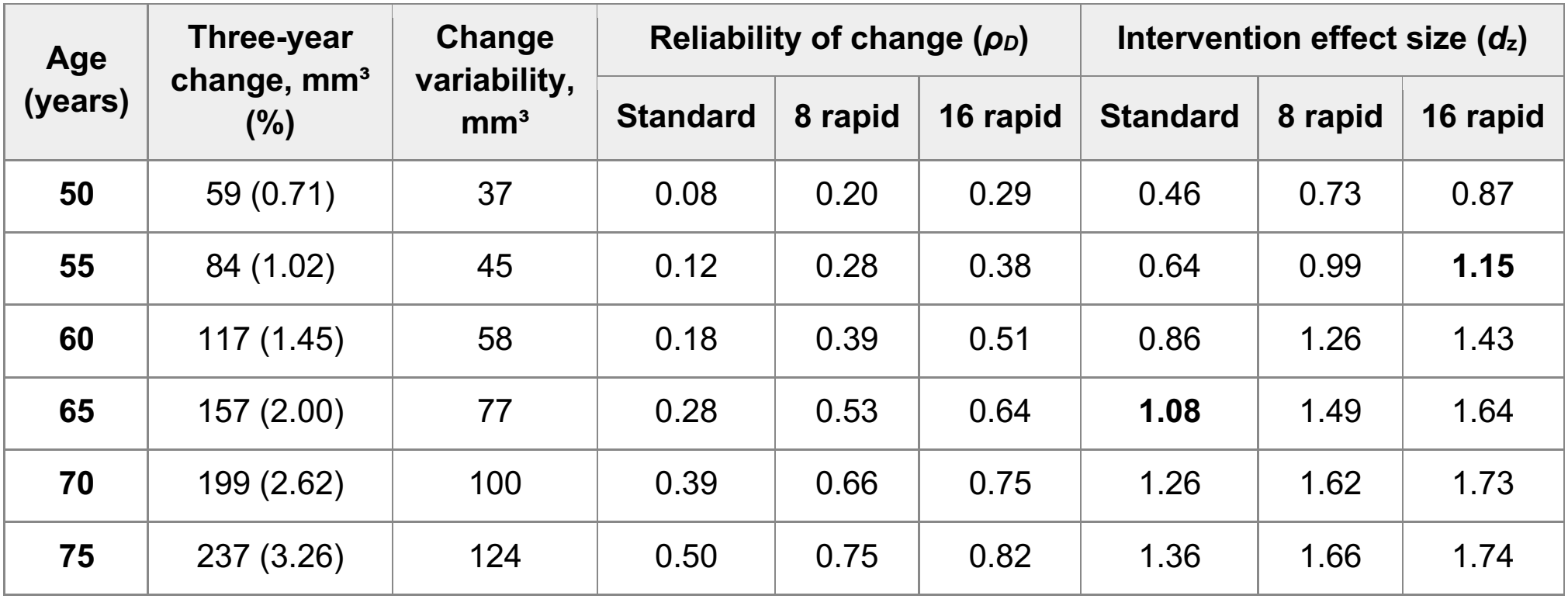
Quantities relevant to exploring change using standard versus pooled rapid scans. Three-year change 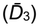 is the mean loss in mm^3^ over the three years at each age based on Grødem et al.’s (2026) rate, the more conservative of the two estimates (% of volume in parentheses). Change variability (*σ*_Δ_) is the between-person SD of that loss (Section 2.4). *ρ*_*D*_ = *σ*^2^_Δ_/(*σ*^2^_Δ_ + *σ*^2^_ε_) is the change-score reliability, and 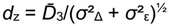 is the standardized within-person change. *σ*^2^_ε_ = 15,240 mm^6^ (standard scan), 5,210 mm^6^ (8 rapid scans), or 3,290 mm^6^ (16 rapid scans over two days; Section 2.3). As an intervention effect size, *d*_z_ here corresponds to detecting a stopping of atrophy but can be considered as a general relative comparator because smaller effects will change the number proportionately (a 50% slowing would cut in half this value at each age). Bold values show that *d*_z_ with 16 rapid scans over two days at age 55 slightly exceeds *d*_z_ with a standard scan at age 65.

| **Age (years)** | **Three-year change, mm<sup>3</sup> (%)** | **Change variability, mm<sup>3</sup>** | **Reliability of change (*ρ<sub>D</sub>*)** |  |  | **Intervention effect size (*d*<sub>z</sub>)** |  |  |
|  |  |  | **Standard** | **8 rapid** | **16 rapid** | **Standard** | **8 rapid** | **16 rapid** |
|---|---|---|---|---|---|---|---|---|
| **50** | 59 (0.71) | 37 | 0.08 | 0.20 | 0.29 | 0.46 | 0.73 | 0.87 |
| **55** | 84 (1.02) | 45 | 0.12 | 0.28 | 0.38 | 0.64 | 0.99 | **1.15** |
| **60** | 117 (1.45) | 58 | 0.18 | 0.39 | 0.51 | 0.86 | 1.26 | 1.43 |
| **65** | 157 (2.00) | 77 | 0.28 | 0.53 | 0.64 | **1.08** | 1.49 | 1.64 |
| **70** | 199 (2.62) | 100 | 0.39 | 0.66 | 0.75 | 1.26 | 1.62 | 1.73 |
| **75** | 237 (3.26) | 124 | 0.50 | 0.75 | 0.82 | 1.36 | 1.66 | 1.74 |

**Table 3.**
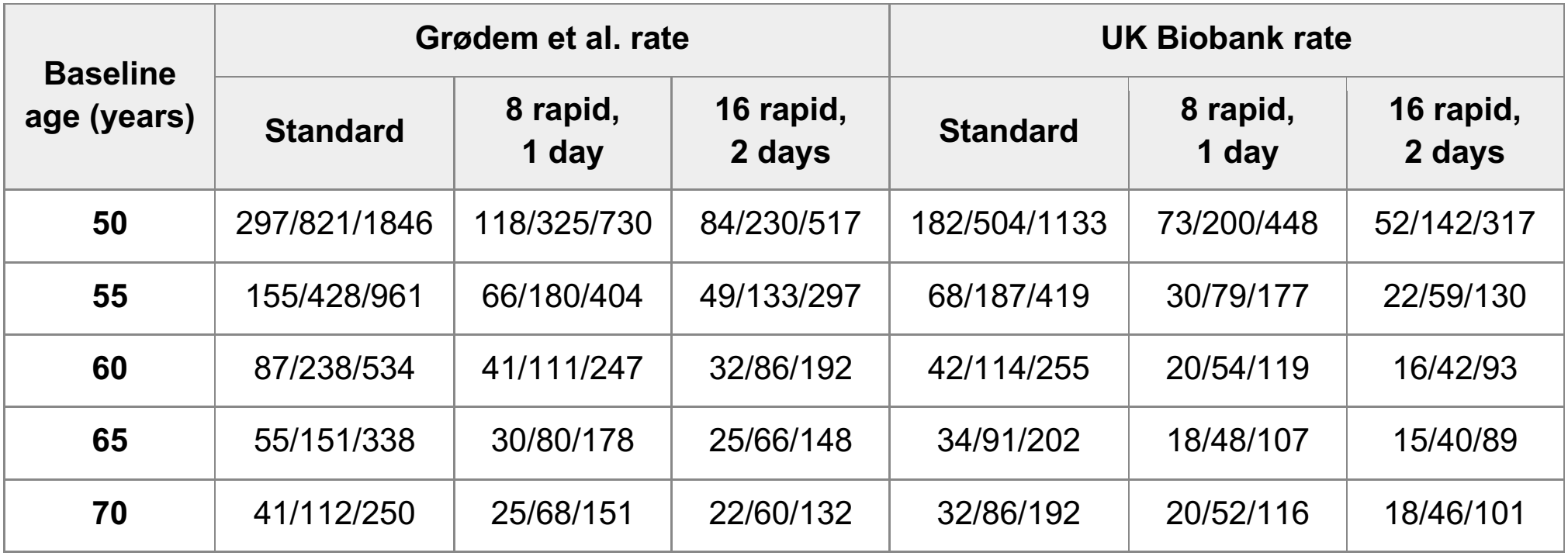
Participants per arm to detect a slowing of atrophy over a three-year longitudinal interval. Two-arm trial, 80% power, two-sided α = 0.05. Each cell shows the sample sizes for a 50%, 30% and 20% slowing, all including measurement error (*σ*^2^_ε_ = 15,240 mm^6^, 5,210 mm^6^, or 3,290 mm^6^ for standard, 8 rapid, or 16 rapid scans over two days, respectively) and Grødem et al.’s (2026) estimate of between-person variation in change (45 mm^3^ at age 55; Table 2). Values are rounded up. UK Biobank rates are averaged across women and men.

**Figure 3.**
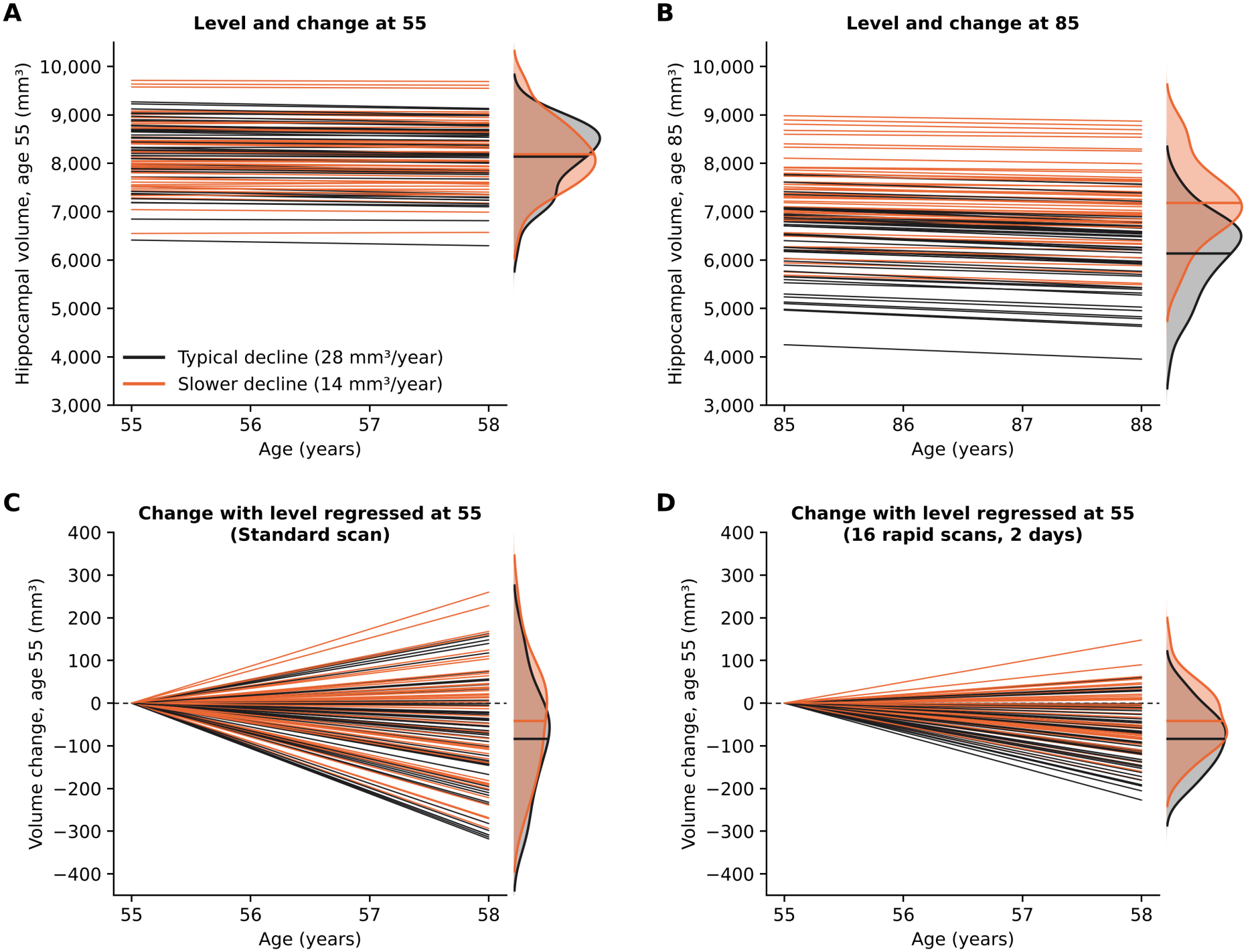
Differences in level between people hide a group difference that is present and can be measured by comparing longitudinal rates of change with the baseline level regressed. One hundred simulated people aged 55 are plotted with half experiencing typical decline (black lines; 28 mm^3^ per year, Grødem et al.’s mean rate) and half with slower decline (orange lines; 14 mm^3^ per year). Volume at 55 has the same mean and SD in both groups (8,221 and 668 mm^3^), and true three-year change varies between people within each group with a SD of 42 mm^3^. This is the most conservative set of estimates in this paper. Shaded curves at the right of each panel show each group’s distribution at the end of the three years, and horizontal lines mark the group means. (**A**) True volume from 55 to 58 (with no error). (**B**) The same people from 85 to 88, after each group followed Grødem et al.’s accumulating mean loss with typical and slowed decline for three decades. Each person kept their own relative atrophy rate across the interval. By 88 the group means differ by about 1,040 mm^3^. (**C, D**) The same people at 55 measured with error plotted to show change from each person’s own baseline scan, using a standard (ADNI-type) scan (**C**; *σ*^2^_ε_ = 15,240 mm^6^) or 16 rapid scans at each timepoint acquired over two days (**D**; *σ*^2^_ε_ = 3,290 mm^6^). The dashed line marks no change. Within each group, the SD of measured change decreases from 130 mm^3^ (C) to 71 mm^3^ (D), against a true SD of 42 mm^3^. The group difference that is invisible in level at age 55 (**A**) emerges in the change scores and is robust with precision estimation (**D**).

To account for this additional source of variance, we estimated the timepoint error directly in the same data. The timepoint means of each person depart from a straight line by more than the error within timepoints predicts, and the excess gives a timepoint error variance of 683 mm^6^ (95% interval 246 to 1,187). A change score spans two timepoints, so this error adds about 1,370 mm^6^. To be conservative, we included this additional error and assumed that it cannot be corrected within a study, which gives *σ*^2^_ε_ = 15,240 mm^6^ for a standard scan, 5,210 mm^6^ for 8 rapid scans and 3,290 mm^6^ for 16 rapid scans over two days (*σ*_ε_ = 123, 72 and 57 mm^3^). These larger values are used throughout, except in the heterogeneity test of Section 2.7. There the timepoint error would either be mistaken for true heterogeneity or, if accounted for, lower the power of the test. We leave it out to place the heterogeneity test on its strongest footing, so the power reported for it, which we will argue is already weak, is likely a liberal upper bound.

### 2.4. Between-person heterogeneity

People’s brain aging trajectories naturally change at different rates, and unaccounted-for between-person heterogeneity will decrease the power to detect differences between people. To include such an effect in our simulations, we used estimates of between-person variance in change from the Grødem et al. (2026) model. For every year from ages 18 to 100, the authors provided the posterior mean and 95% posterior interval of the estimates of between-person variance of latent change, *σ*^2^_Δ_, which excludes measurement error. The SD of true change, *σ*_Δ_, grows with the interval: at age 55 it is 15, 45 and 76 mm^3^ over one, three and five years (95% intervals 12–18, 38–54 and 66–91 mm^3^). Thus, for 55-year-olds the estimated natural heterogeneity of the true change is 45 mm^3^ with an upper bound of 54 mm^3^.

We used 45 mm^3^ at age 55 for analyses that included between-person heterogeneity, except for the sensitivity analysis in Figure 5G, which explored the impact of an even larger unaccounted-for between-person heterogeneity of 75 mm^3^. The solid lines in Figure 2 do not include this between-person heterogeneity term in order to isolate the effect of the change rate, while the dotted lines in Figure 2 and the values in Table 3 include the term to illustrate how heterogeneity increases required sample size. Each estimate that includes this term uses *σ*_Δ_ for its own baseline age and interval: the three years after its baseline age, or each interval from age 55 in Figure 2C, interpolated between whole years.

### 2.5. Reliability, effect size and power

Reliability, *ρ*_*D*_, was estimated as *σ*^2^_Δ_/(*σ*^2^_Δ_ + *σ*^2^_ε_), and the effect size, *d*_z_, as 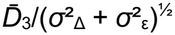. Here *σ*^2^_ε_ combines the error estimated as in Elliott et al. (2026) with the additional timepoint error estimated in the same data (Section 2.3), and 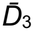 and *σ*_Δ_ come from Grødem et al. (2026; Sections 2.1 and 2.4). The reliability of volume uses the between-person variance of latent volume and a single-session error variance of *σ*^2^_ε_/2, which assumes independent errors at the two visits of a change score. Sample size per arm is for a two-sample *t*-test with equal arms (two-sided α = 0.05, power 0.80), solved with the noncentral *t* distribution and rounded up. This estimate agrees within about one participant with the normal approximation used for atrophy trials (Fox et al., 2000), *n* ≈ 2(*z*_0.975_ + *z*_0.80_)^2^(*σ*^2^_Δ_ + *σ*^2^_ε_)/*δ*^2^, with *δ* = 0.5 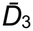 for a 50% slowing and 0.3 or 0.2 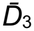 for a 30% or 20% slowing. The number needed to detect the mean decline itself uses a one-sample *t*-test on change scores. Analyses used Python 3.13 with NumPy 2.5, SciPy 1.18, pandas 3.0 and Matplotlib 3.11.

### 2.6. Simulated groups

Figure 3 simulates 100 people aged 55 in two groups of 50. In both groups, volume at 55 has the mean and between-person SD of Grødem et al.’s model at that age (8,221 and 668 mm^3^). True three-year change has a mean loss of 84 mm^3^ (Grødem et al.’s rate) or 42 mm^3^ (half that rate) and an SD of 42 mm^3^ within each group (half the mean loss, slightly below Grødem et al.’s estimate of 45 mm^3^), independent of volume. For Figure 3B, each person’s volume uses Grødem et al.’s mean loss from age 55, or uses half of that loss rate to simulate slowed atrophy, plus each person’s own accrued deviation in three-year change (i.e., a person who is atrophying more quickly in the first year continues their same accelerated atrophy across the full longitudinal interval). Measured volumes add independent errors with variance *σ*^2^_ε_/2 at each timepoint, so that measured change has error variance *σ*^2^_ε_. The same standardized errors, with mean zero and no correlation with true values within each group, were used. Power in Figure 4 uses the within-group SD of 42 mm^3^, the *σ*^2^_ε_ values above and the two-sample *t*-test described above.

**Figure 4.**
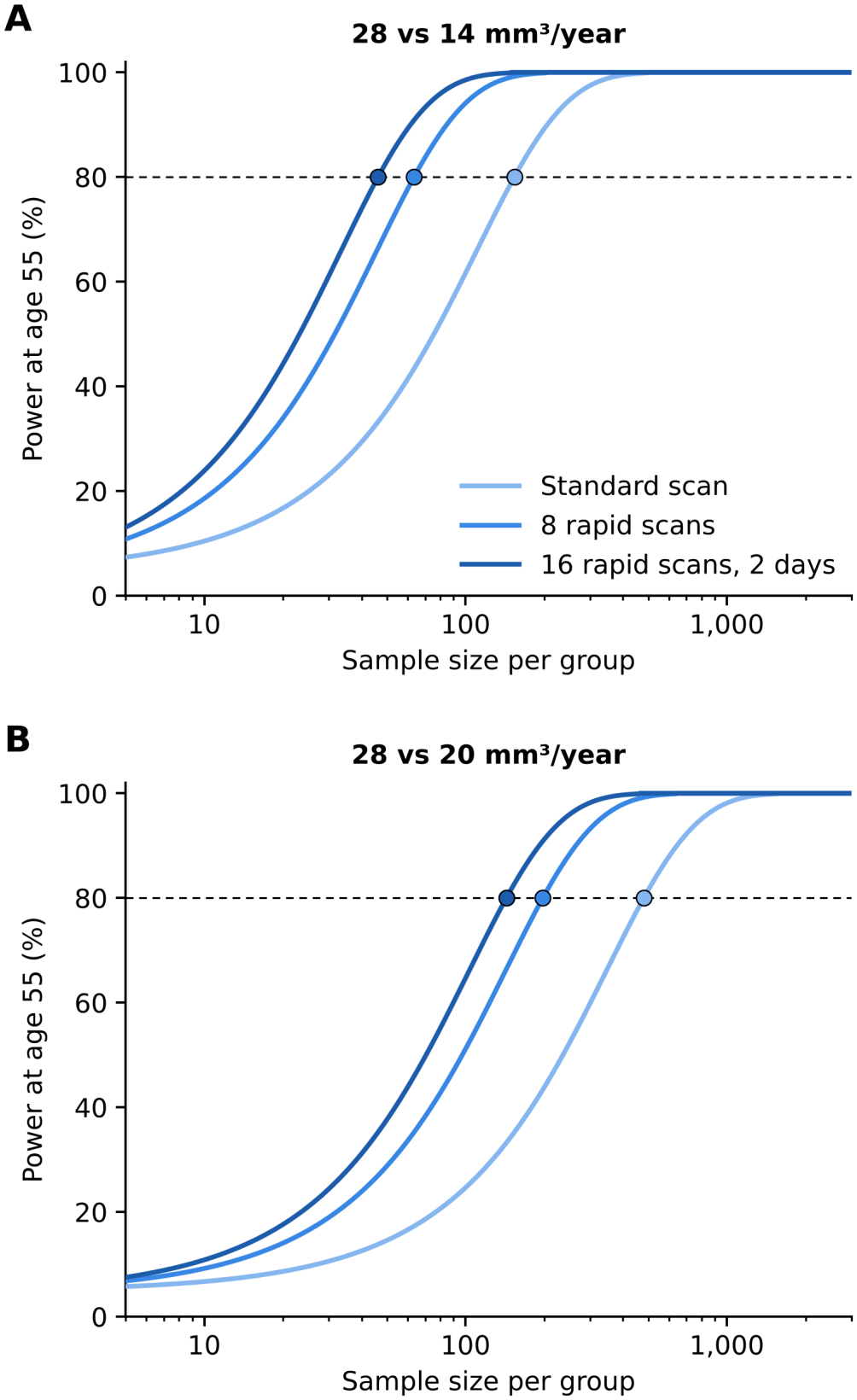
Power to detect a difference in three-year hippocampal change between two groups at age 55 is plotted. The three lines represent separate plots of the required sample size for a standard scan (*σ*^2^_ε_ = 15,240 mm^6^), 8 rapid scans (*σ*^2^_ε_ = 5,210 mm^6^) and 16 rapid scans over two days (*σ*^2^_ε_ = 3,290 mm^6^). True change varies within each group with an SD of 42 mm^3^ (same as Figure 3). (**A**) Groups declining 28 and 14 mm^3^ per year, a difference of 42 mm^3^ over three years, equivalent to a 50% slowing. (**B**) Groups declining 28 and 20 mm^3^ per year, a difference of 24 mm^3^, equivalent to a 29% slowing. Dots mark 80% power (dashed line): 154, 64 and 47 participants per group in A, and 482, 198 and 144 in B. Sixteen rapid scans over two days require about a third of the participants of a standard scan.

**Figure 5.**
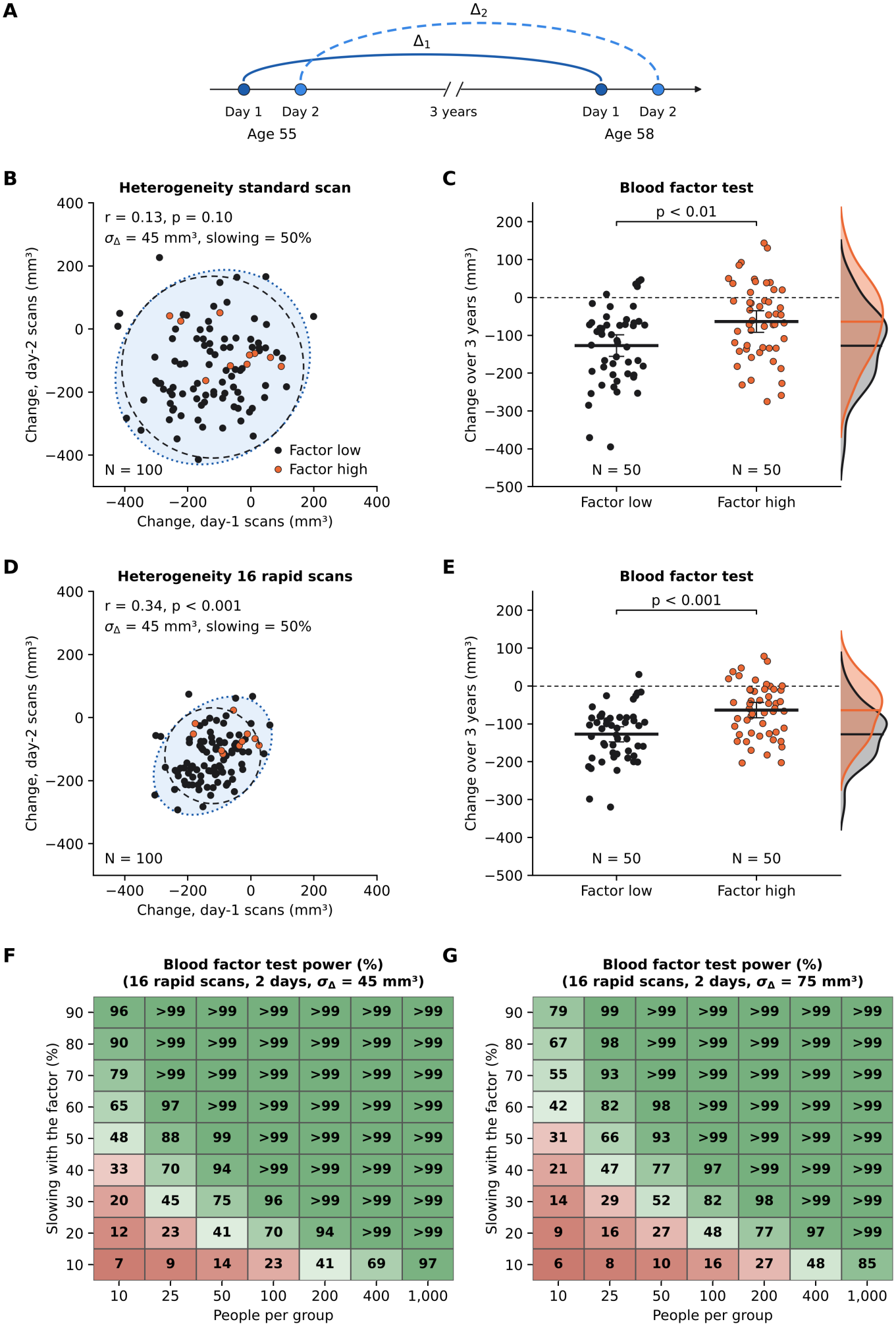
Power to detect the aging trajectory difference in people with a hypothetical blood factor that slowed brain aging. Simulated people aged 55 with low levels of the factor lose volume at the UK Biobank mean rate (black; about 127 mm^3^ over three years), and those with high levels, split at a threshold for illustration, lose 50% less (orange). Between-person variation in true three-year change, including the factor’s contribution, is *σ*_Δ_ = 45 mm^3^. (**A**) In this simulation, each person is scanned on two separate days at age 55 and again on two days at age 58. The day-1 change (Δ_1_) compares the day-1 scans across the three years and the day-2 change (Δ_2_) the day-2 scans, giving two independent measurements of the same true change. (**B, D**) Heterogeneity test in 100 people, a tenth of whom have high factor levels. Each person’s three-year change measured from the day-2 scans against their change from the day-1 scans, colored by group, with one standard scan on each day (**B**) or 16 rapid scans, 8 on each day (**D**). Because errors on separate days are independent in this simulation, the covariance of the two change scores estimates *σ*^2^_Δ_; *r* is their correlation, with one-sided *p*. The dashed circle marks the 95% region expected from measurement error alone, and the shaded ellipse the 95% region expected with *σ*_Δ_ = 45 mm^3^. (**C, E**) Blood factor test in 50 people with high and 50 with low factor levels, using each person’s change averaged over both days, for the scans of the panel at left, with means and 95% confidence intervals. The groups differ by 64 mm^3^. Shaded curves at right show each group’s distribution. (**F, G**) Power of the blood factor test with 16 rapid scans over two days (two-sided α = 0.05), by slowing and people per group, for a factor carried by 10% of people with *σ*_Δ_ held at 45 mm^3^ (**F**) or 75 mm^3^ (**G**). Cells are red below 40% power (darkest at the lowest values) and green from 40% (darkest at 99% or more). A test of heterogeneity must find extra variance without knowing which subset of people carries it, while a test of a measured factor uses that information, increasing the power of the test.

### 2.7. Heterogeneity and factor tests

Figure 5 simulates people aged 55 who lose the UK Biobank mean of about 127 mm^3^ over three years. In this simulation, a hypothetical blood factor is set to reduce that atrophy rate by 50% in a subset of people. The hypothetical blood factor is a stand-in for any factor that influences atrophy (e.g., diet, exercise program, sleep patterns, etc). Critically, the effect of the blood factor is modeled to reduce the rate within the existing natural rate variability between people. In this manner, unaccounted-for natural variability works against detecting the effect, as it does in real studies. In the extreme case, where the factor is affecting atrophy in a fraction of people and unaccounted-for natural variability is large relative to the factor’s effect, the overall change in between-person SD due to the factor will be negligible.

The between-person SD of true three-year change is set at *σ*_Δ_ = 45 mm^3^ in total based on Grødem et al. (2026). For a factor that is present in a fraction of people, *p*, that changes mean loss by *δ*, the remaining natural SD is (*σ*^2^_Δ_ − *δ*^2^*p*(1 − *p*))^½^: 40.7 mm^3^ for a 50% slowing and 44.0 mm^3^ for a 25% slowing with *p* = 0.1. Each day’s change score has error variance 13,870 mm^6^ (one standard scan per day) or 3,850 mm^6^ (8 rapid scans per day). The heterogeneity test is a one-sided test of the correlation between the day-1 and day-2 change scores in 100 people (a tenth with high factor levels), whose expected value is *σ*^2^_Δ_/(*σ*^2^_Δ_ + 13,870 mm^6^) = 0.13 for standard scans and *σ*^2^_Δ_/(*σ*^2^_Δ_ + 3,850 mm^6^) = 0.34 for rapid scans. These day values leave out the timepoint error (Section 2.3), so Figures 5B and 5D show the heterogeneity test at its best. That is, including the timepoint error would reduce the significance.

The factor test compares a separate sample of 50 people with high and 50 with low factor levels using the noncentral *t* distribution (Section 2.5). Timepoint error is included to provide the most conservative estimates. Under these assumptions, the largest difference in change a factor can produce is ((*σ*^2^_Δ_ − *s*^2^)/(*p*(1 − *p*)))^½^ for a natural SD *s* of 30 mm^3^, expressed as a percentage of the UK Biobank loss. Power in Figure 5F uses *σ*^2^_ε_ = 3,290 mm^6^ for the averaged change and the natural SD at each slowing with *p* = 0.1, with *σ*_Δ_ of 45 mm^3^. As a further sensitivity test to show how power is reduced if the natural (unaccounted-for) variability is even greater, Figure 5G uses a substantially increased *σ*_Δ_ of 75 mm^3^.

## RESULTS AND DISCUSSION

### 3.1. Hippocampal volume is declining across ages 50 to 60

Grødem et al. (2026) describe the hippocampus as remaining “relatively stable until around 60 years of age, after that accelerated decline is observed”. Relative to the differences between people, this is an accurate statement. Their own mean trajectory nevertheless shows that atrophy is occurring in the 50s. They note that hippocampal volume “gradually decrease[s] until around 55 years of age, followed by an acceleration of the rate of change”. Their published rate of change, reanalyzed here and expressed as a percentage of their mean volume, is 0.21% per year at age 50, 0.31% at 55 and 0.44% at 60, and it nearly doubles again by 70 (0.82%; Figure 1; Table 1).

We made our own assessment of the longitudinal rate of change in 2,054 women and 1,736 men aged 48–71 by directly analyzing data from the UK Biobank. These estimates show a similar pattern but a faster estimated loss in midlife as compared to Grødem et al. (2026): 0.46% and 0.52% per year at age 55, and 0.63% and 0.71% at 60, in women and men, respectively. Moreover, the rate of change is significantly accelerating between the ages of 50 and 54 in both men and women, and again from ages 54 to 58 (Figure 1). Thus, by all accounts longitudinal atrophy is detectable in middle age and found to be accelerating.

Placing these values in context, over a three-year longitudinal span in people aged 55, Grødem et al.’s rate gives a mean loss of 1.02% (84 mm^3^), and the UK Biobank rates give 1.38% in women and 1.56% in men (Table 1). The UK Biobank losses are about 1.4 times larger than Grødem et al.’s estimates (Figure 2A). Possible contributors to the differences in rate estimates include the smoothness of Grødem et al.’s splines, which they note do not capture changes on shorter time scales, and differences in modeling, cohort mix and the FreeSurfer implementation, although the samples overlap (Grødem et al.’s sample includes 1,287 UK Biobank participants). Both estimates are reported here to illustrate convergence, with Grødem et al.’s rate treated as the conservative reference.

### 3.2. Between-person differences and within-person precision are different quantities

Grødem et al.’s central result is a statement about between-person variance. At a given age, the spread of hippocampal volume across people combines stable differences in baseline level with differences in accumulated change, and they estimate how much of that spread is explained by the early-adult levels. The answer is nearly all of it before the age of 60. At age 55 specifically, the between-person SD of volume in their model is 668 mm^3^, which is about 8% of the mean volume. That is 8 times the mean loss over the next three years combined (84 mm^3^) and 15 times the between-person SD of that loss (45 mm^3^; Table 2). Measured against differences between people, as Grødem et al. note, a three-year change is vanishingly small.

Grødem et al.’s second result, that studies before 60 have low reliability for detecting individual differences in change, is also a between-person conclusion. For a two-visit change score *D*_i_ = Δ_i_ + ε_i_, where Δ_i_ is person *i*’s true change and ε_i_ the error of the measured change, the reliability of change is *ρ*_*D*_ = *σ*^2^_Δ_/(*σ*^2^_Δ_ + *σ*^2^_ε_) – the share of the variance of observed change that reflects true differences between people (Buckner et al., 2026)^1^. When people of the same age change at similar rates, *σ*^2^_Δ_ is small. Under such circumstances, *ρ*_*D*_ will be low unless measurement error is even smaller, which it is not for people under 60 with typical scanning procedures. Specifically, with Grødem et al.’s between-person variation in change and a standard scan’s measurement error, *ρ*_*D*_ for a three-year change score at age 55 is expected to be about 0.12 by our estimates (Table 2).

However, measurement precision is a distinct quantity and detection of change is a different goal. The error variance of a change score, *σ*^2^_ε_, describes how different a person’s measured change is from their true change, and it can be estimated within people, without reference to how much people differ from one another (Bland and Altman, 1986; Guyatt, Walter, and Norman, 1987; Mellenbergh and van den Brink, 1998; for recent discussion see Buckner et al., 2026). Over one year, with the timepoint error added (Section 2.3), we estimate *σ*^2^_ε_ is 15,240 mm^6^ for a standard scan (ADNI3 protocol; *σ*_ε_ = 123 mm^3^) and 5,210 mm^6^ for the average of 8 rapid compressed-sensing scans (*σ*_ε_ = 72 mm^3^). *σ*^2^_ε_ is further reduced to 3,290 mm^6^ when 16 rapid scans are spread over two days at each timepoint because day-to-day error can be averaged (*σ*_ε_ = 57 mm^3^).

Reliability coefficients are poor proxies for this precision because their denominators contain between-person variance. The standard scan whose three-year change score has a reliability near 0.12 at age 55 has a reliability of volume of about 0.98 (an intraclass correlation; Shrout and Fleiss, 1979), because the between-person variance of volume (668^2^ ≈ 446,000 mm^6^) dwarfs the error variance of a single session (*σ*^2^_ε_/2 ≈ 7,600 mm^6^). The error terms differ only 2-fold (*σ*^2^_ε_/2 for one session, *σ*^2^_ε_ for a change score), whereas the between-person variances differ more than 200-fold (446,000 mm^6^ for volume, about 2,000 mm^6^ for between-person differences in three-year change).

These are important practical considerations because an intervention trial measures within-person change. Each participant serves as her or his own baseline, and the stable level noted by Grødem and colleagues, which dominates the spread of volumes across a group, cancels from the change score. Key inputs to a power analysis for a two-arm intervention trial are the mean change 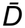, the true response heterogeneity of that change *σ*^2^_Δ_, and the measurement error *σ*^2^_ε_ (Buckner et al., 2026). Scaled by the noise of a change score, the mean three-year change from age 55, 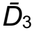 (84 mm^3^), becomes 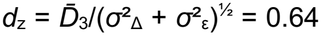 with a standard scan, 0.99 with 8 rapid scans, and 1.15 with 16 rapid scans (Table 2). Detecting the mean decline itself, with no comparison group, would take 22 participants with a standard scan, 11 with 8 rapid scans, and as few as 9 with 16 rapid scans (which is lower than recommended for detection of a large effect size in Cohen, 1988).

These are modest sample sizes and may be surprising given Grødem et al.’s emphasis. The reason for the divergence is that the conclusions drawn here and those of Grødem et al. describe the same change against different denominators. Against stable differences between people, as Grødem et al. report, three-year change is extremely small. But against the measurement error of a change score that removes baseline differences, as explored here and relevant to detecting differences in aging trajectories, it may be sufficiently large.

### 3.3. Power analysis for detecting an effect on midlife brain aging in an intervention trial

To illustrate these points, we provide a power analysis applied to a hypothetical (idealized) intervention trial. Consider a two-arm trial with scans at baseline and after three years, designed to detect a 50% slowing of hippocampal atrophy with 80% power at two-sided α = 0.05. For participants enrolled at age 55, such a slowing would yield a between-arm difference of 42 mm^3^ over three years with Grødem et al.’s conservative rate and 64 mm^3^ with our estimated UK Biobank rate. Counting measurement error only, a standard scan needs 137 participants per arm at baseline age 55 (Figure 2B, solid line). Eight rapid scans, which take just under 10 min of scanning per day, need about a third as many, 48, roughly in proportion to the two error variances. With the UK Biobank rate, a standard scan needs 60 participants per arm, and pooling 8 rapid scans drops that need to just 22 participants. If participants are scanned twice before and after the three-year interval (four sessions in total), the required sample size reduces to 31 participants per arm with Grødem et al.’s rate and 14 with the UK Biobank rate.

Adding unaccounted-for between-person variation in change raises the number needed at age 55 from 137 to 155 per arm with a standard scan, from 48 to 66 with 8 rapid scans, and from 31 to 49 with 16 rapid scans over two days (Figure 2B, dotted line; Table 3). Under such conditions, the advantage of rapid over standard scans narrows because true differences between people (heterogeneity) is a property of the sample that competes with detection of the intervention effect.

The effect of between-person variation grows with baseline age^2^. At age 70, including the influence of between-person heterogeneity raises the needed sample size with a standard scan by about 60%, from 26 to 41 (Figure 2B).

The size of the intervention effect is also critical. A 30% slowing rather than a 50% slowing requires nearly three times as many participants, and a 20% slowing more than six times as many (Table 3). Follow-up interval length also matters because the mean change signal grows with the increasing interval, as discussed in Grødem et al. (see also Vidal-Piñeiro et al., 2025). Counting measurement error only, a one-year trial at age 55 with a standard scan needs 1,406 participants per arm. That is 10 times the sample size needed for a three-year interval (Figure 2C). Between-person variation in change also grows with the interval (*σ*_Δ_ at age 55 is 15 mm^3^ over one year and 76 mm^3^ over five), so including it slightly lessens the gain from longer follow-up. For example, note how increasing the interval begins to provide diminishing returns after 3 or 4 years especially when between-person heterogeneity is considered (Figure 2C, dotted lines).

Figure 3 illustrates these points with 100 simulated people aged 55, half declining at Grødem et al.’s mean rate of 28 mm^3^ per year and the other half declining at 14 mm^3^ per year. Differences in baseline level between people overshadow the difference in change between the groups. Over three years the two groups are indistinguishable by level. The difference in aging trajectory, which is truly in the data, is invisible (Figure 3A). However, if the slower group continues to lose volume at half the typical rate as atrophy accumulates with age, the difference between groups becomes dramatic at age 85 (Figure 3B).

Illustrating how detection of within-person change behaves differently, if change is measured from each person’s own baseline at age 55, the same difference between the groups that was obscured in the analysis above is clearly present (Figure 3C). Furthermore, the effect size increases as measurement error reduces from a standard scan to pooled rapid scans (Figure 3D; Sections 2.3 and 2.6). The difference in distributions between the groups is now readily observed.

Measurement error is estimated to be reduced further by pooling additional rapid scans at each timepoint. With 16 rapid scans acquired in low-burden sessions split over two days (~20 min scanning per day), *σ*^2^_ε_ falls to 3,290 mm^6^. Figure 4 shows what these acquisitions mean for power. To detect declines of 28 versus 14 mm^3^ per year at age 55, equivalent to a 50% slowing, requires 154 participants per group with a standard scan, 64 with 8 rapid scans and 47 with 16 rapid scans (Figure 4A). For projected declines of 28 versus 20 mm^3^ per year – a remarkably small rate of change – the corresponding sample sizes are 482, 198 and 144 (Figure 4B).

### 3.4. Observing factors that modify midlife brain aging

Grødem et al.’s finding that individual differences in change are small before 60 raises a further question: if heterogeneity in the rate of change is not easily detected at 55, can any factor, such as a blood factor level or lifestyle factor, be found to relate to change at that age? After all, a factor can relate to change only if change varies, since any variance a factor explains must itself be part of *σ*^2^_Δ_. The below analyses reveal that (1) failing to detect heterogeneity is, in practice, weak evidence that a relevant factor is absent in a subset of the population and (2) the power to detect midlife modifiers of aging trajectories is likely sufficient for studies at practical sample sizes.

A test of heterogeneity seeks to detect extra variance in change without knowing which subset of the sample gives rise to it. The variance must be pulled out without independent constraints, making detection of heterogeneity a high bar to clear. For example, an omnibus test of heterogeneity might ask whether the variance component for true change exceeds zero, using either the correlation between two separately measured change scores from the same people (Buckner et al., 2026) or the variance in change that remains once measurement error, estimated from repeat sessions, is subtracted from total variance. Such tests require the variability in change to be large across the sample relative to the measurement error, which it is not in typical studies of brain aging.

Figure 5 illustrates the power difference to detect heterogeneity versus a targeted effect. 100 simulated people aged 55 are plotted with 10 people (a tenth) possessing high levels of a hypothetical blood factor that causes atrophy to slow to half the typical rate. Typical decline follows the UK Biobank rate, and between-person variation in true three-year change, including the factor’s contribution, is *σ*_Δ_ = 45 mm^3^, matching Grødem et al.’s estimate. Even though the sample includes a subset whose aging trajectory is different, the change scores from the two days correlate only weakly with a standard scan on each day (*r* = 0.13, *p* = 0.10; Figure 5A, B), and a study of this size would detect such heterogeneity about 35% of the time at best. The direct test, comparing a separate sample of 50 people with high and 50 with low levels of the factor, finds the groups clearly distinct (*p* < 0.01; Figure 5C) and would succeed about 88% of the time. The direct test separates the two better primarily because it is isolating a subset of individuals with the blood factor and comparing them to those with low levels (Figure 5E)^3^. Reframed as required sample size, detecting the heterogeneity with 80% power requires 380 people with standard scans, whereas detecting the direct effect of the blood factor requires 40 per group. With 16 rapid scans, the direct test needs 21 people per group for a 50% slowing and 82 for a 25% slowing (Figure 5F). If *σ*_Δ_ were 75 mm^3^, well above Grødem et al.’s interval, these numbers rise to 35 and 138 (Figure 5G). A further point worth making is that, even when a test of heterogeneity is null, it is still informative through its upper confidence bound, which is the largest between-person variance in change that the data cannot rule out^4^.

These estimates come with caveats and limitations. The error variances were estimated from a sample that included people with mild cognitive impairment (MCI) and dementia (Elliott et al., 2026) and so may overstate error for healthy adults in their 50s. That might suggest we have understated the power to detect a change in midlife. However, multi-site trials, scanner changes over three years and broader community samples would presumably increase error in an implemented real-world study. Furthermore, between-person variation in change was set at the posterior mean of Grødem et al.’s model (95% interval at 55, 38–54 mm^3^ over three years). Dropout, unusable scans, and covariate adjustment were not considered. The sensitivity test in Figure 5G conservatively shows sample size requirements for between-person variation that is well above the upper bound of Grødem et al.’s estimates (75 mm^3^ over three years at age 55). In addition, confounds that may impact practical aspects of study design were not considered. For example, a lifestyle factor or demographic (e.g., men versus women) might covary with differences in movement or other factors that bias estimates in unexpected ways. All of these factors will impact required sample sizes and interpretation in real-world observational and intervention studies.

The most consequential consideration for practical use is that we do not yet know whether there exist measurable factors that affect brain aging in the detectable range. The power analyses in Figure 5 suggest that modestly sized studies could detect slowing in midlife that is 30% or larger. A multi-site study of 500 or so people per arm could reasonably expect to detect a 10% slowing. However, if modifiers of brain aging exert their effects below the 10% range, then efforts at the scale of the UK Biobank or large phase III clinical trials will be required (i.e., sample sizes of thousands to tens of thousands). What the present results show is that midlife is not uniquely challenging. Atrophy is present, accumulating, and can be measured. If cluster scanning approaches are employed, the power to detect atrophy change in 55-year-olds is about the same as detecting the relatively larger changes in 65-year-olds using traditional scanning techniques, and the power to detect change is not that different from detecting change in unimpaired 70-year-olds (Table 2). Detecting modifiers of change in typical aging is challenging both in midlife and at older ages because atrophy rates are relatively modest when change associated with neurodegeneration is removed.

## CONCLUSIONS

Change in midlife has long been a focus of lifespan theory (Willis and Schaie, 2005). What the present analyses suggest is that study of midlife brain aging trajectories is practical. We demonstrate that midlife change is present, replicable, and likely sufficiently large to study within people. Grødem et al.’s own mean trajectory implies a three-year loss of 84 mm^3^ at age 55, of the same order as the estimated error of a change score (72–123 mm^3^). Estimates of change in midlife we recomputed from the UK Biobank data are even more favorable. This amount of change in relation to measurement error should provide sufficient signal to detect differences between aging trajectories. Furthermore, allowing a longer interval for change to accumulate (e.g., 3-4 years), and using precision scanning approaches (e.g., scanning using burst sampling over a few days; Elliott et al., 2026) make the study of brain aging trajectories in midlife possible using modest sample sizes.

## DISCLOSURE OF GENERATIVE AI USE

Generative AI (Anthropic, Claude Opus 5.5 and Fable 5.2) was used to perform the power calculations and simulations, generate figure drafts and revisions, and develop and revise text, which the authors extensively reviewed and edited. No individual-level UK Biobank participant values were exposed to generative AI. The authors take full responsibility for all content.

## CODE AND DATA AVAILABILITY

All data were re-analyses of the data previously published in Elliott et al. (2026). Code used to generate all figures are available upon request.

## ACKNOWLEDGMENTS

We thank Edvard Grødem for providing the estimates from the model of Grødem et al. (2026) and for thoughtful feedback. We also thank Anders Fjell for comments. The UK Biobank analyses were conducted under application number 67237. This research was supported by NIH grants R01AG067420, U24AG092760, the Simons Foundation grant 81125, and the Vranos Family Fund.

## Footnotes

1 Grødem et al. (2026) report the correlation between the change estimated from two scans and each person’s latent change rate at the last session. With errors independent of true change and each person’s rate constant over the interval, that correlation is √*ρ*_*D*_.

2 This produces a seemingly paradoxical pattern in Table 3. When the acquisition uses 16 rapid scans over two days, the required sample size levels off after age 65 (32, 25 and 22 per arm at 60, 65 and 70) and even rises slightly with the UK Biobank rate (16, 15 and 18). When measurement error is this small, sample size depends mainly on the ratio of between-person variation in change to the mean loss, and after age 60 Grødem et al.’s between-person variation grows about as fast as their mean loss. If unaccounted-for heterogeneity is larger than expected, the sample size needs will further increase.

3 An implication is that, to get the full benefit of this test, participants would need to be screened for levels of the factor before longitudinal study or, alternatively, selected from an ongoing longitudinal study for detailed assessment on the measure of interest. If a pre-existing sample is available in which the factor is measured in everyone, including all participants in the analysis and handing the factor as a continuous variable might be the most powerful test (see Alf and Abrahams, 1975 for discussion).

4 If a fraction of people, *p*, carry a factor and other between-person differences in change have an SD of *s*, the difference in mean change between carriers of the factor and the others can be at most be ((*σ*^2^_Δ_ − *s*^2^)/(*p*(1 − *p*)))^½^. With *s* = 30 mm^3^, a bound on *σ*_Δ_ of 45 mm^3^ still allows a factor carried by half the population to slow atrophy by about half (71% if the factor accounted for all the variation, *s* = 0, and 32% if *s* were 40 mm^3^). Rarer factors might slow atrophy by more. Small between-person differences in change at 55 therefore do not make the search for modifiers of brain aging futile, but they do favor targeted comparisons where individuals carrying high levels of the factor are isolated over general tests of variance.

